# Dose moves the output, not the accuracy: a pre-registered in-domain test of a cell-perturbation foundation model

**DOI:** 10.64898/2026.12.16.774690

**Authors:** Yaoyao Dong, Mingzheng Li, Qianyu Wang, Mengyao Yin, Congying Xie, Linxi Li

## Abstract

Cell-perturbation foundation models are trained on chemical screens that contain dose series, but whether the concentration written in a prompt is used as a dose has not been tested inside the model’s own training domain. We pre-registered an in-domain test of CellGemma’s concentration field. On the `tahoe` decoder and its bundled A549 baseline we varied only the `Concentration` value (0.04–10 μM, six points) for 40 compounds sampled from L1000 (GSE70138, A549, 24 h) and generated 546 responses: 40 compounds × 6 doses × 2 seeds (480), plus 6 third-seed pilot runs and 60 weak-control runs (10 compounds × 6 doses, seed A). The pre-registered primary endpoint asked whether the predicted down-set at dose d matched the measured response at that same dose better than at the other five doses. The mean dose-matching advantage was 0.0023 (95% CI −0.0024 to 0.0071; one-sided permutation P = 0.145; 23/40 compounds positive), so the endpoint was not met. The concentration field nevertheless changed the predicted output: changing the dose altered the predicted down-set far more than changing the seed (mean Jaccard 0.112 between 0.04 and 10 μM against 0.602 between seeds; 40/40 compounds), and the difference persisted after controlling for output length (J_dose 0.115 vs J_seed 0.537 among runs that reached the 1,024-token cap). Accuracy against the measured z-scores was near chance and flat across dose (mean AUC 0.515; mean per-compound Spearman with dose −0.057). In this read-out, the concentration token changed the answer without making it more dose-specific.

## 1. Introduction

Cell-perturbation foundation models, which include single-cell foundation models trained on large compendia (Cui et al., 2024; Theodoris et al., 2023; Hao et al., 2024) and perturbation-specific predictors (Roohani et al., 2024; Lotfollahi et al., 2023; Hetzel et al., 2022), are now proposed as new approach methodologies for chemical safety assessment (Wang et al., 2026; Ukaegbu et al., 2026). They follow a longer line of new approach methodologies in which high-throughput and computational methods prioritise chemicals for testing (Dix et al., 2007; Tice et al., 2013), a line begun by the Three Rs (Russell and Burch, 1959). They are trained on large compendia of chemical and genetic screens. Those screens contain dose series: Tahoe-100M spans broad dosage ranges (Zhang et al., 2026), SciPlex3 four concentrations (Srivatsan et al., 2020), and a subset of LINCS L1000 compounds a six-point series (Subramanian et al., 2017). Dose is therefore part of the vocabulary of the task. CellGemma, an open model of this class, takes a prompt that names the drug, gives its SMILES and states a `Concentration:` value, and returns a ranked list of responsive genes together with a dataset-specific `ExpressionDecoder` that turns that list into expression changes (Wang et al., 2026; Google DeepMind, 2026).

Whether the concentration field is used as a dose, inside the model’s own domain, has not been tested. The audits and benchmarks that appeared in the weeks after the model’s release address other questions. One line of work asks how a prediction is scored: the definition of the ground truth decides the verdict (Dong et al., 2026a), summary metrics can be blind to the strategy a model actually uses (Lapuschkin et al., 2019; Geirhos et al., 2020), the area under the ROC curve is a problematic summary of a ranking (Hand, 2009), and models are seldom reported in enough detail to know what was measured (Mitchell et al., 2019). Another asks whether the model’s outputs are stable across contexts: out-of-distribution audits have reported static-prior anchoring (Pham et al., 2026), benchmark shortcuts and clinical confounding (Rocha-Gomes, 2026a), numerical instability of the gene lists under a change of precision (Lee, 2026), and a dependence of prompt behaviour on whether the disease gene is among the top-1,000 expressed genes (Chai and Karniadakis, 2026). Calibration and alternative read-outs have been proposed (Rocha-Gomes, 2026b), as have causal frameworks for what to measure next (Ramachandra, 2026). Applications have been attempted in CAR-T therapy (Ling et al., 2026), in acute myeloid leukaemia (Bayindir, 2026), and in a general benchmark of single-cell foundation models (Cupaioli and Merelli, 2026).

The chemical arm of CellGemma was recently audited with cadmium as the test case (Dong et al., 2026b). In that study most of what the model returned was not a response to the input: a median of 58% of every predicted down-regulated set, and 76% under a second decoder, belonged to a fixed group of 1,000 genes carrying the most negative global shift in the decoder itself. Cadmium could not be separated from its vehicle, it separated from the other metal chlorides under one decoder and not under the other, and the concentration token did not behave as a dose. That observation was made on one out-of-domain metal, at four exploratory concentrations, with a single decoder and a single seed, enough to raise the question but not to answer it. That study also showed the need for a primary endpoint fixed before the data were seen.

We report the in-domain test. We pre-registered a single primary endpoint, the **dose-matching advantage** (DMA), on a six-point measured dose series from LINCS L1000: 40 compounds drawn by a fixed random rule from 148 eligible compounds, six concentrations (0.04 to 10 μM) in one cell line at one time, two seeds, and the prompt held fixed except for the number after `Concentration:`. The primary question is whether the predicted down-set at dose d is more aligned with the measured response at that same dose than with the measured response at the other five doses. A model that uses the concentration field as a dose would show a positive DMA; a model that treats it only as a token would not.

The concentration field changes the predicted output far more than the seed does, in 40 of 40 compounds, and this difference persists after controlling for output length. The change is not dose-specific. The pre-registered primary endpoint is not met (mean DMA 0.0023, P = 0.145 one-sided), accuracy against the measured z-scores is near chance and flat across the six doses, and the ordering it produces is uncorrelated with that of the measured dose–response.

## 2. Results

### 2.1 Design and data

We started from the LINCS L1000 Phase II data set (GSE70138; Subramanian et al., 2017; Koleti et al., 2018): all A549 signatures at 24 h for which a compound had a complete six-point dose series (0.04, 0.12, 0.37, 1.11, 3.33, 10 μM). There were 263 such compounds (1,743 signatures). Of these, 148 had a measurable response at the top dose (the number of genes with |z| > 2, n_de, at 10 μM was at least 100), and from this eligible set 40 compounds were drawn by `numpy.random.default_rng(20261216)`. Ten compounds with low response (n_de at 10 μM ≤ 40) were taken as a weak-control panel. Three of the 40 drawn compounds lacked a PubChem SMILES and were replaced, in the order the draw had fixed, by the next three names on the same list. The final panel is 40 primary compounds plus 10 weak controls (Figure 1a; Supplementary Table S1).

**Fig. 1.**
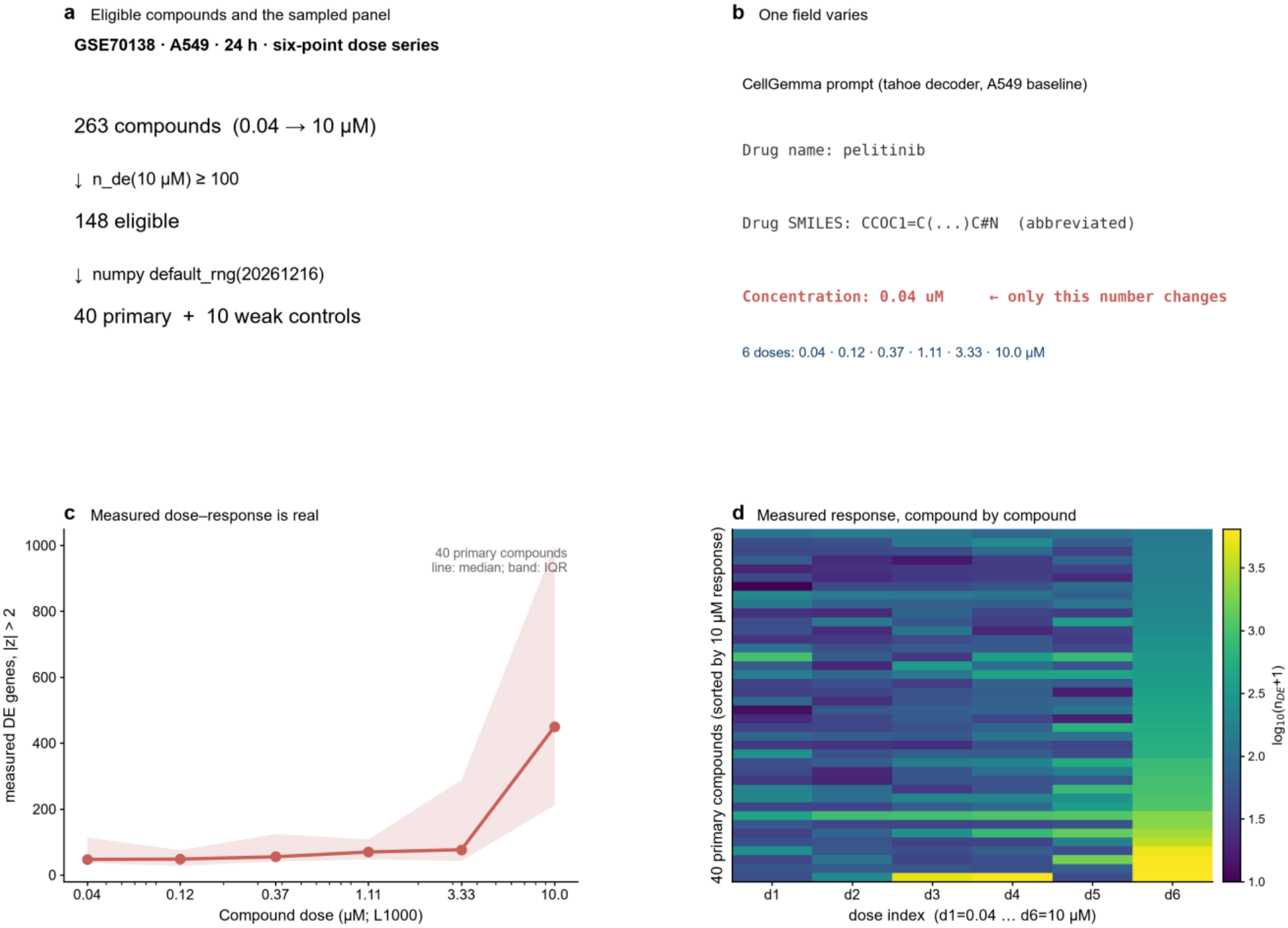
Design and the measured dose series. (a) From 263 L1000 A549 24 h compounds with a complete six-point dose series, 148 had a measurable response at 10 μM (n_de ≥ 100); 40 were drawn by a fixed random rule (seed 20261216) as the primary panel, with 10 weak-control compounds. (b) The prompt was held fixed across doses except for the number after `Concentration:` (example: pelitinib at 0.04 μM; SMILES abbreviated for display). (c) Measured dose–response of the 40 primary compounds: median number of genes with |z| > 2 against dose; band, interquartile range. (d) Measured n_de per compound across the six doses (log10 scale), compounds sorted by 10 μM response.

The measured response of the panel is dose-dependent: across the 40 primary compounds the median number of genes with |z| > 2 rises from 47 at 0.04 μM to 449.5 at 10 μM (Figure 1c), with the per-compound series in Figure 1d. This measured response is the reference against which dose-matching was scored.

Each prompt followed the template used previously (Dong et al., 2026b): the model’s own preamble, the drug name and SMILES, the `Concentration:` value, the `Source:` top-1,000 genes of the bundled A549 control cell, the `Mean Global prediction:` top-1,000, and the `Target:` token. The decoder was `tahoe`, the only small-molecule decoder for which the checkpoint ships a baseline: `controls_sample.json` holds `tahoe` and `k562` only, and the other candidate decoders (`l1000`, `sciplex`, `emeraldbay`) have no baseline in the checkpoint. Within a compound, the prompt was identical across doses except for the number after `Concentration:` (Figure 1b).

Generation was on an NVIDIA A100-SXM4-40GB in bfloat16 with sampling temperature 0.7 and 1,024 new tokens. The 40 primary compounds were run at all six doses with seed A (20261216) and seed B (20261217); the 6 pilot compounds also received a third seed (C, 20261219) at 10 μM; the 10 weak compounds were run at all six doses with seed A. That is 480 + 6 + 60 = 546 generations, all completed without error (Supplementary Table S1). Before any main run, a pilot on 6 compounds was required by pre-registration to clear a gate: a dose change had to change the prediction more than a seed change. It did, in 6/6 compounds (see 2.2). The pre-registration was written before the pilot and was not amended.

### 2.2 The concentration field is read

Changing only the number after `Concentration:` changed the predicted down-set far more than changing the seed. Across the 40 primary compounds the mean Jaccard similarity between the down-sets at 0.04 μM and 10 μM (same seed) was **0.112**; between two seeds at the same dose, averaged over the six doses, it was **0.602** (Figure 2a). The difference δ = J_seed − J_dose averaged **0.490** and was positive in **40 of 40** compounds (Figure 2b); the same held for the up-set (J_seed 0.581 vs J_dose 0.136). In the pilot panel the gate was met in 6/6 (δ 0.205–0.692).

**Fig. 2.**
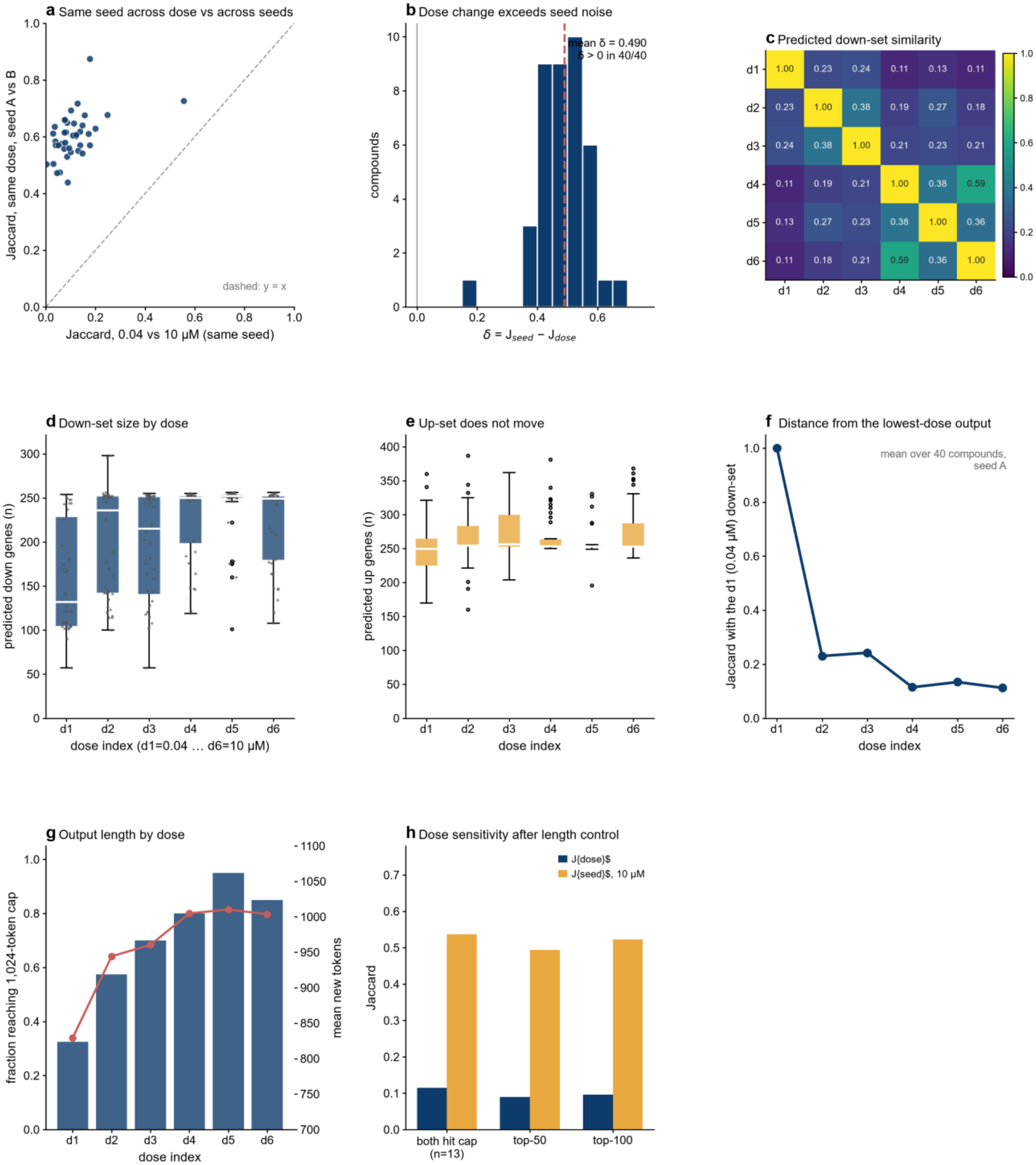
The concentration field moves the predicted output. (a) Jaccard similarity of the predicted down-sets between 0.04 and 10 μM (same seed) against the similarity between seeds at the same dose, per compound (n = 40). (b) Distribution of δ = J_seed − J_dose; dashed red line, mean. (c) Mean Jaccard matrix of the predicted down-sets across the six dose indices (n = 40 compounds, seed A); d1 = 0.04, d6 = 10 μM. (d) Predicted down-set size by dose. (e) Predicted up-set size by dose. (f) Mean Jaccard of the dose-d down-set with the d1 down-set. (g) Output length by dose: bars, fraction of seed-A runs reaching the 1,024-token cap; line, mean new tokens (right axis). (h) Dose sensitivity after length control: J_dose (0.04 vs 10 μM) and J_seed (10 μM, seed A vs B) for compounds whose two runs both reached the cap (n = 13), and for the top-50 and top-100 down tokens of each list.

The dose–dose similarity matrix (Figure 2c) shows the structure of that change. The 0.04 μM down-set is the outlier: its mean Jaccard with the other five doses is 0.11–0.24 (Figure 2f), and the six doses appear to fall into a low-dose cluster (0.04, 0.12, 0.37) and a high-dose cluster (1.11, 3.33, 10). The dose series is not a smooth gradient.

The size of the predicted down-set also differs at the lowest dose (median 132 genes at 0.04 μM against 236, 215, 250, 252 and 249 at the other five doses; Figure 2d), while the predicted up-set stayed at 250–256 at every dose (Figure 2e). This difference is an output-length effect, not a dose response. Generation stops at the 1,024-token cap in 385 of 546 runs, and far fewer runs reach it at 0.04 μM (13/40, 33%; mean 829 new tokens) than at the other five doses (57–95%; mean 944–1,010 tokens; Figure 2g). Across the 240 primary seed-A runs, new_tokens correlates with n_down (Pearson r = 0.81). Among runs that reach the cap, n_down is 233.3 at 0.04 μM (n = 13; median 244) and 234.1 at 10 μM (n = 34; median 249). Set size is therefore not interpreted as a dose effect. Dose sensitivity is not a length effect: restricting to compounds whose 0.04 and 10 μM runs both reached the cap (n = 13) gives J_dose 0.115 against J_seed 0.537, and comparing equal-length top-50 or top-100 down-sets gives 0.090 against 0.494 and 0.096 against 0.523 (Figure 2h).

### 2.3 Accuracy against the measured dose series is near chance and flat across doses

For every compound and every dose we scored the predicted down-set against the measured z-score vector at the same dose, as a rank AUC (a Mann–Whitney statistic; 0.5 = no enrichment), referred to as accuracy below. Across the 240 compound–dose cells the mean AUC was **0.5148** (Figure 3a): the predicted down-sets are only marginally enriched for the genes that are actually down at that dose. The mean was similar at every dose (0.505, 0.522, 0.523, 0.508, 0.505 and 0.525 from 0.04 to 10 μM; Figure 3b), and the per-compound Spearman correlation between dose and accuracy averaged **−0.057** (positive in 18/40; Figure 3c). The accuracy at 10 μM did not exceed that at 0.04 μM (mean difference +0.020; Wilcoxon P = 0.627; Figure 3d). Accuracy at 10 μM increased with the size of the measured response (Pearson r = 0.55 against log10(n_de + 1), n = 40, P = 2.4 × 10^−4^; Spearman ρ = 0.43, P = 0.006; Figure 3e), and the distribution of accuracy at the two extreme doses was similar (Figure 3f). The mean diagonal AUC was slightly but reliably above 0.5 at the compound level: the per-compound mean exceeded 0.5 in 27 of 40 compounds (sign test P = 0.038), though the effect is small (SD 0.079 across the 240 cells). Eligibility was defined by the response at 10 μM, which may inflate accuracy at that dose; accuracy at 10 μM was not higher than at 0.04 μM (mean paired difference +0.020; P = 0.627), and the weak-control panel showed no positive trend (see 2.5).

**Fig. 3.**
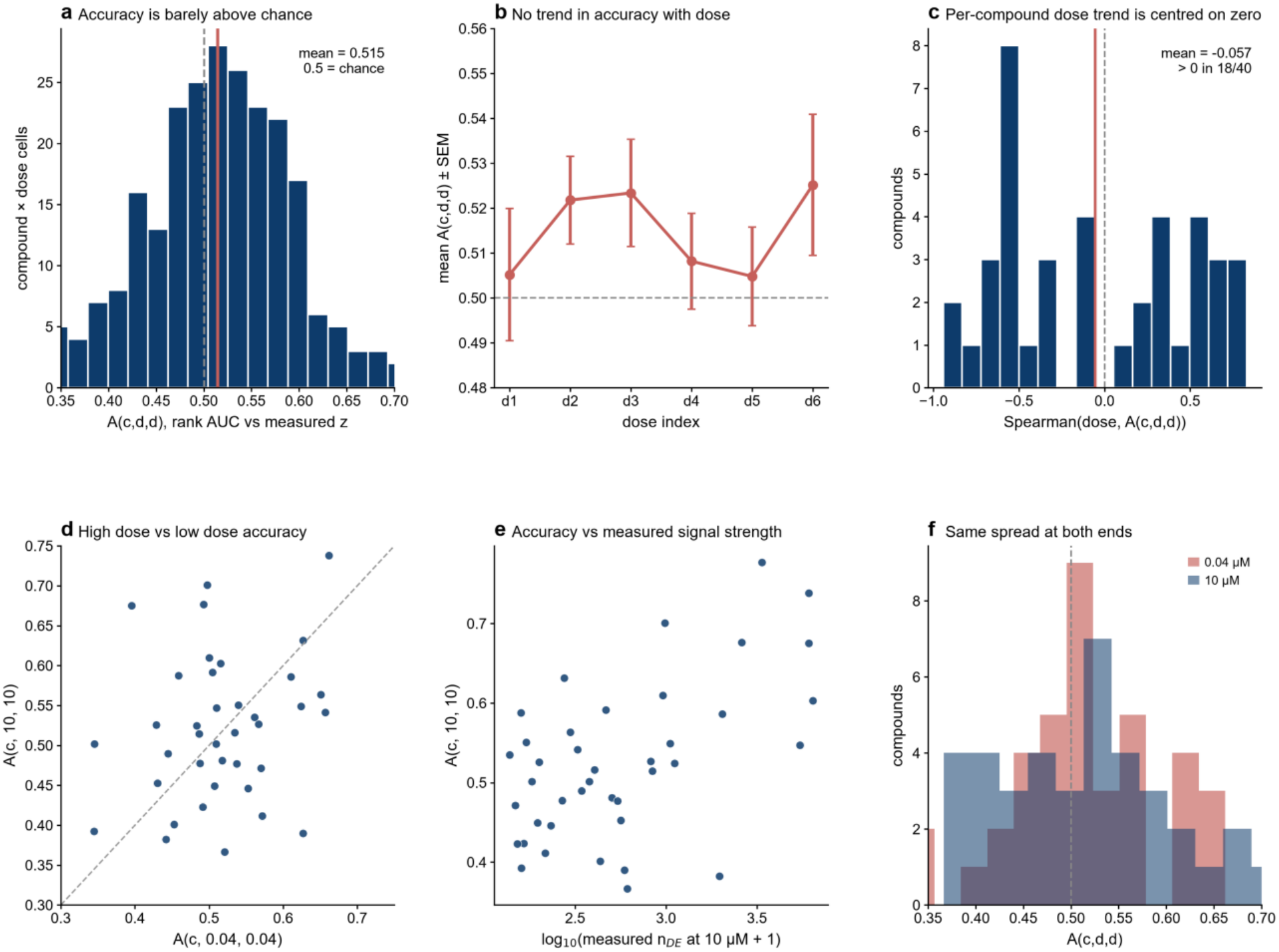
Accuracy against the measured response is near chance and flat across doses. (a) Distribution of A(c,d,d), the rank AUC of the predicted down-set against the measured z at the same dose (240 cells). (b) Mean A(c,d,d) by dose ± SEM. (c) Per-compound Spearman correlation between dose and A(c,d,d). (d) A(c,10,10) against A(c,0.04,0.04). (e) A(c,10,10) against log10(n_de + 1) at 10 μM. (f) Distribution of A(c,d,d) at 0.04 and 10 μM.

The change in the predicted output that the concentration field produces is not accompanied by any improvement in agreement with the measurement at any dose.

### 2.4 The pre-registered primary endpoint is null

The primary endpoint was the dose-matching advantage. For a compound c, let A(c, d, d′) be the AUC of the predicted down-set at dose d against the measured z-score vector at dose d′. The advantage is the mean of A over the matched pairs (d = d′) minus the mean over the 30 mismatched pairs (d ≠ d′); the primary statistic is the mean over the 40 compounds; its null distribution was obtained by 10,000 permutations of the dose labels within each compound.

The observed mean DMA was **0.0023** (SD across compounds 0.0154; 95% CI −0.0024 to 0.0071; n = 40) and **23 of 40** compounds had a positive value (Figure 4a), with DMA(c) distributed around zero (Figure 4f). The mean diagonal AUC was 0.5148 and the mean off-diagonal AUC 0.5125 (Figure 4c). The one-sided permutation P was **0.145** (z = 1.07 against the permutation mean of 0; Figure 4b). The pre-registered criterion (one-sided α = 0.05) was not met. The 95% confidence interval of the mean DMA, −0.0024 to 0.0071, excludes an advantage larger than 0.0071 AUC. Compounds with a larger dose-induced change (lower J_dose) did not show a larger advantage (Spearman ρ = 0.146, P = 0.37; Figure 4e); the diagonal and off-diagonal means were nearly identical compound by compound (Figure 4d).

**Fig. 4.**
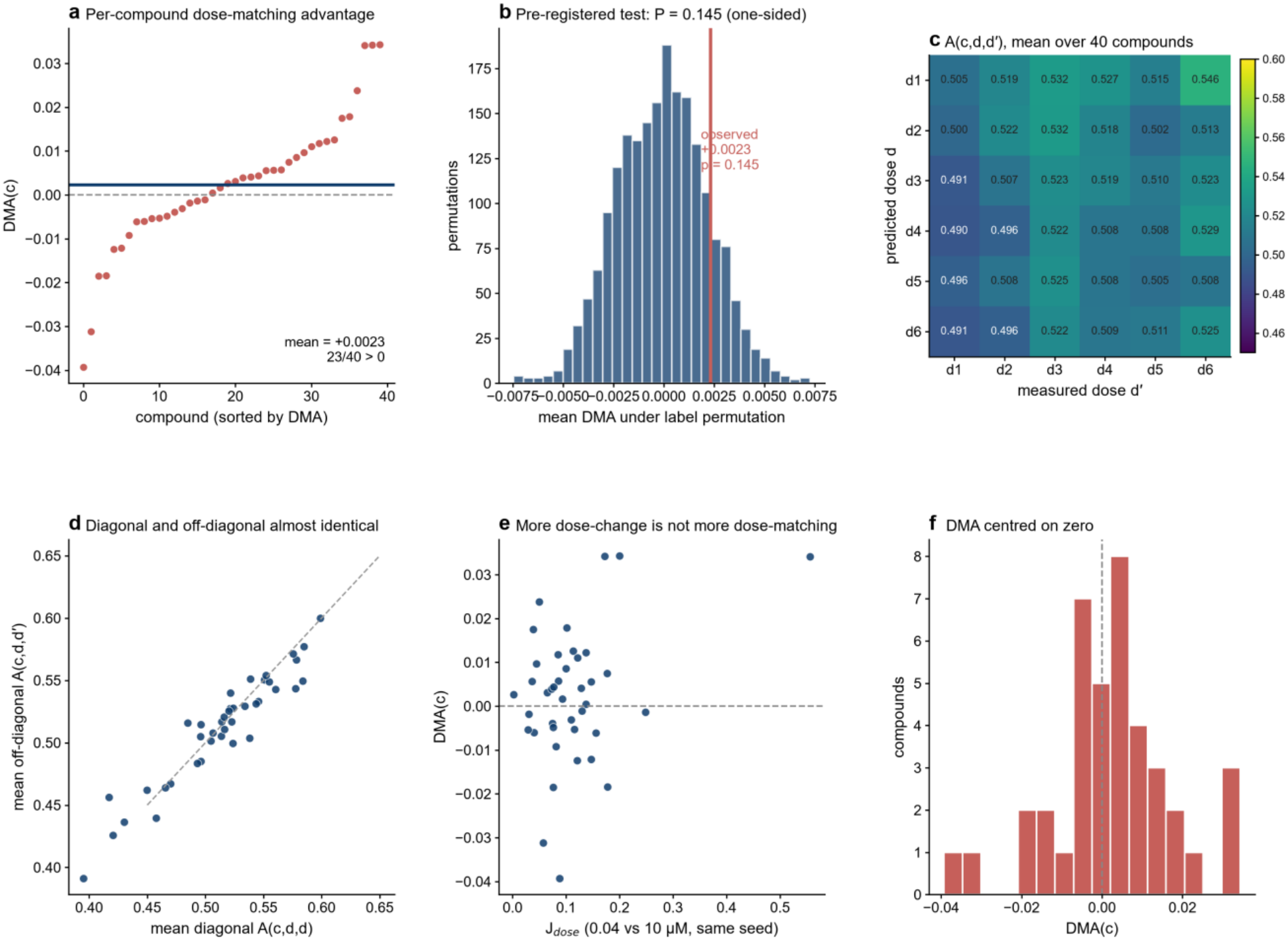
The pre-registered primary endpoint is null. (a) Dose-matching advantage DMA(c) per compound, sorted (n = 40); horizontal line, mean; dashed line, zero. (b) Null distribution of the mean DMA under 10,000 label permutations; red line, observed. (c) Mean A(c,d,d′) matrix of 40 compounds; diagonal cells are the matched pairs. (d) Mean diagonal against mean off-diagonal A, per compound. (e) DMA against J_dose. (f) Distribution of DMA(c).

The pre-registered conclusion is that the dose label carries no detectable information for this read-out: the predicted response at dose d is no more aligned with the measured response at d than with the measured response at another dose.

### 2.5 Robustness and controls

The weak-control panel (10 compounds with n_de at 10 μM ≤ 40) behaved like the primary panel: the mean J_dose was 0.101 (vs 0.112 in the primary panel; Figure 5a), and its down-set medians were 129 at 0.04 μM and 161–252 at the other doses (Figure 5b). The sensitivity to the dose token is therefore not a property of strongly responding compounds. In an exploratory analysis, this panel, selected for a low response at 10 μM rather than a high one, showed no positive accuracy–dose trend: its mean diagonal AUC by dose was 0.557, 0.543, 0.538, 0.500, 0.507 and 0.508 (overall 0.526; per-compound dose–accuracy Spearman −0.20, positive in 4/10; 10 μM minus 0.04 μM = −0.049, Wilcoxon P = 0.193).

**Fig. 5.**
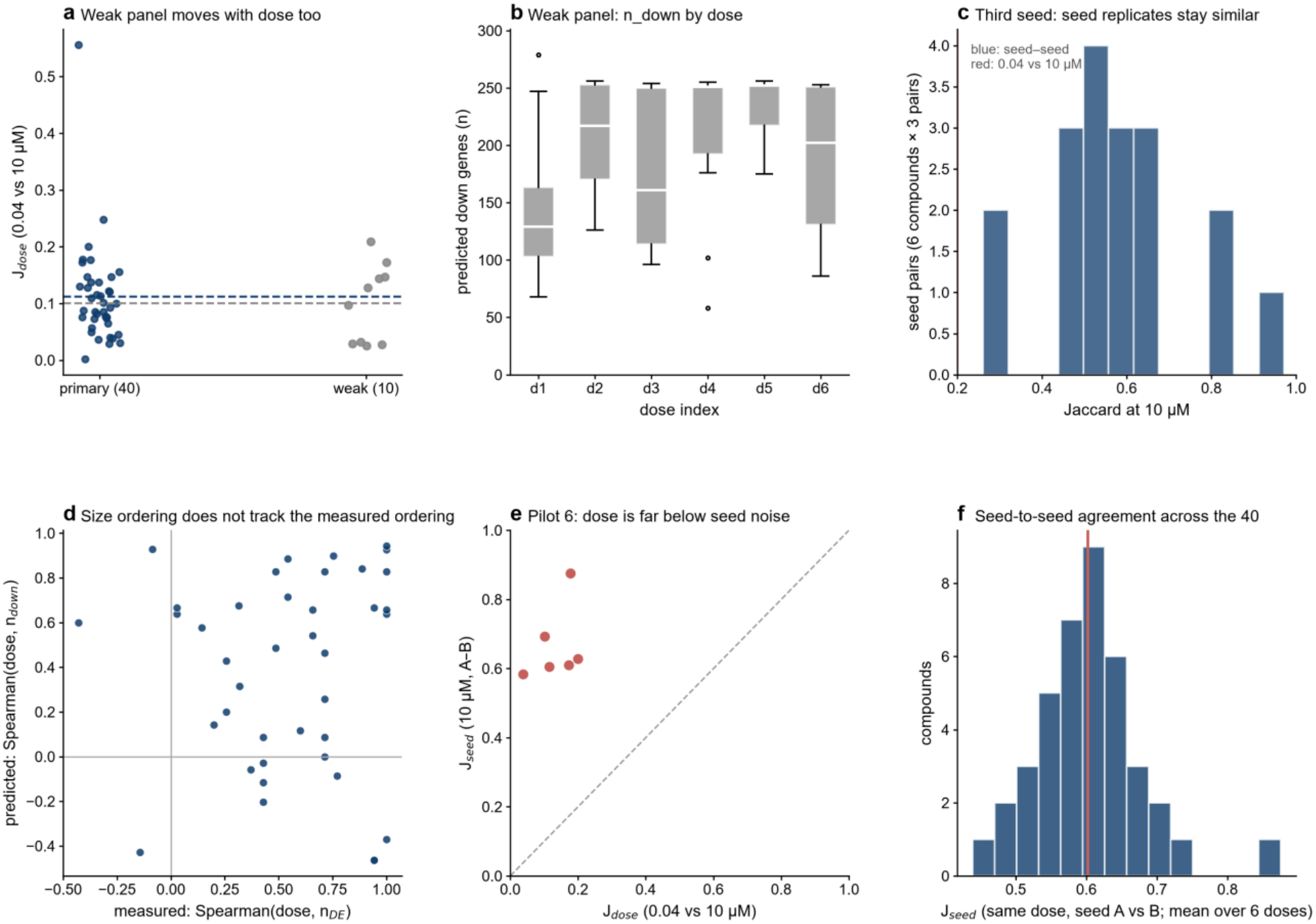
Robustness. (a) J_dose in the 40 primary compounds and the 10 weak controls. (b) Weak-control down-set size by dose. (c) Seed-to-seed Jaccard at 10 μM among the three seeds of the 6 pilot compounds (blue) against their J_dose (red lines). (d) Per-compound Spearman(dose, n_down) against Spearman(dose, n_de measured). (e) Pilot 6: J_dose against J_seed (10 μM, A–B). (f) Distribution of J_seed across the 40 primary compounds.

The third seed in the 6 pilot compounds confirmed that the seed-to-seed agreement is high (pairwise Jaccard 0.26–0.97 at 10 μM; Figure 5c) while J_dose stays at 0.04–0.20 in the same compounds (Figure 5e); across all 40 compounds J_seed averaged 0.602 (Figure 5f). Two exploratory replications, not part of the pre-registered primary, gave the same answer: with seed B the mean DMA was 0.0029 (24/40 compounds positive; per-compound correlation with seed A 0.73), and with the up-set (sign reversed) 0.0021 (23/40 positive). The ordering of the predicted set size across doses was uncorrelated with the ordering of the measured response: per-compound Spearman(dose, n_down) averaged 0.383 against 0.544 for the measured n_de, and the two were essentially unrelated across compounds (Pearson r = 0.025, P = 0.88; Figure 5d).

### 2.6 Exploratory: is the null a matter of power?

Two exploratory analyses bear on whether the null reflects a lack of dose information or a lack of overall accuracy. First, as a sensitivity calculation at the observed between-compound SD of DMA (0.0154, n = 40), a mean DMA of 0.0060 would have been detected with 80% power (one-sided α = 0.05); the observed mean was 0.0023 and its 95% CI (−0.0024 to 0.0071) excludes an advantage larger than 0.0071 AUC. This sensitivity calculation is post hoc and depends on the observed SD. The sign test on 23/40 positive values was not significant (P = 0.43). Second, DMA tracked how accurate a compound’s predictions were: the 20 compounds whose mean diagonal AUC was above the median had a mean DMA of 0.0082 against −0.0036 for the other half (Mann–Whitney P = 0.021), and across the 40 compounds Spearman ρ was 0.449 (P = 0.004). Because DMA contains the diagonal term, both statistics were compared with a dose-label permutation null: the association is not a mechanical consequence of that term (permutation P = 0.002 for both). These exploratory analyses indicate where a higher-accuracy model, or a larger panel, could be tested.

## 3. Discussion

We tested whether the number written after `Concentration:` acts as a dose in the model’s own training domain. The output depends on the field: changing the number changes the predicted response reproducibly, in every one of 40 compounds, far more than changing the seed does. The change is not dose-specific: the predicted down-set at a dose does not preferentially match the measured response at that dose, accuracy against the measurement is barely above chance and does not depend on dose, and the pre-registered primary endpoint is not met.

Two things could produce this pattern. First, the concentration field may act as a categorical cue, mostly a contrast between the lowest value and the others. The block structure of the dose–dose Jaccard matrix (Figure 2c) is consistent with this: the response is not graded. Second, the model’s overall agreement with the measured L1000 response in this setting is weak (mean AUC 0.515), so there is little signal to be dose-matching. The primary endpoint was chosen to be scoreable even when accuracy is low; a model with no accuracy would give DMA near zero, and that is what we see. Whether a more accurate model would also be more dose-specific remains open.

The result extends an earlier observation about the same model. For cadmium, an out-of-domain metal, the concentration token did not behave as a dose (Dong et al., 2026b), which could have been an out-of-domain artefact. In the present in-domain test, on the model’s own dose-varying training data and in a cell line present in those screens, the token again moved the output without making it more accurate. The observation is therefore not confined to the cadmium case.

A concentration value should not be read as a dose–response prediction without a dose-specific validation: changing the value changes the answer, but the answer at the chosen dose is not thereby the answer for that dose. A test of “dose sensitivity” that asks only whether the output changes with dose would pass, but that is not a test of dose–response. The endpoint used here, which compares matched and mismatched dose pairings, can be computed for any model and any dose series and costs one permutation test. In reporting, the design fits in one paragraph: the doses, the number of compounds, the seeds, the metric and the null.

An exploratory analysis suggests that the null is not simply a power failure: with 40 compounds the design would have detected a mean DMA of 0.006 at 80% power, and the observed value was 0.0023. But the endpoint is conditional on the model’s absolute accuracy, which was near chance. In a post hoc split, DMA was larger where accuracy was higher (Spearman ρ = 0.449): the 20 compounds above the median accuracy had a mean DMA of 0.0082 against −0.0036 below it (Mann–Whitney P = 0.021). These analyses were not pre-registered and mark the direction in which a higher-accuracy model, or a larger panel, could be tested.

The study has several limits. It covers one decoder (`tahoe`), one cell line (A549), one measured data set (L1000), one time point (24 h), and one model generation; the `l1000`, `sciplex` and `emeraldbay` decoders were not tested because the checkpoint ships no baseline for them. The pre-registration was frozen internally and archived with the data rather than lodged in a public registry. The measured series rests on a single signature in 94.9% of the compound–dose cells of the source six-point set and in 87.5% of the 240 cells of the primary panel, so the measured reference is noisy. Eligibility was defined by the response at 10 μM, which may inflate accuracy at that dose; accuracy at 10 μM was not higher than at 0.04 μM, and the weak-control panel showed no positive trend either. A larger panel, a second decoder with a baseline, or a dose series with replicate signatures might change the picture. The design can be reused on future model versions; a positive DMA would then indicate dose-specific matching.

The point extends beyond dose. A model whose answer changes when the prompt changes can look responsive even when the responses do not pertain to the stated condition. Whether the matched condition does better than the mismatched one is the relevant test.

## 4. Methods

### 4.1 Data

LINCS L1000 Phase II level 5 data (GSE70138). Signatures were taken for cell_id A549 with pert_itime 24 h and pert_type trt_cp; pert_idose was parsed to a numeric concentration in μM. Compounds with a complete six-point dose series were retained. A compound was eligible if the number of genes with |z| > 2 at 10 μM was at least 100 (n = 148). The primary panel was drawn with `numpy.random.default_rng(20261216)` from the 148; the next 20 names in the same permutation were kept as a reserve. Three drawn compounds (BRD-K68548958, KIN001-242, WZ-3105) had no PubChem record by name; they were replaced, in order, by the first three reserve names with a PubChem record (AZD-4547, LDN-193189, SB-939). Ten weak-control compounds (n_de at 10 μM ≤ 40) were drawn with the same generator. The measured z-score matrix has 12,328 genes; gene symbols were matched to the predicted gene symbols in upper case (no duplicate symbols).

### 4.2 Model and prompt

CellGemma-E4B (`google/cellgemma-e4b`; Google DeepMind, 2026) with the `tahoe` ExpressionDecoder. Prompt: the official preamble, then `Drug name: <name>`, `Drug SMILES: <smiles>`, `Concentration: <d> uM`; blank line; `Source: <top-1000 by expression>`; `Mean Global prediction: <top-1000 of max(0, control + mean_delta_global)>`; `Target:`. The baseline was `controls_sample.json[“tahoe”][“cells”][0]` (A549). The prompt template is byte-identical to that used by Dong et al. (2026b); only the concentration number differs between the six doses. `Source:` and `Mean Global prediction:` were recomputed from the control expression (not from the stored prompt sentence), as in that study.

### 4.3 Generation

546 jobs: 40 compounds × 6 doses × 2 seeds (20261216, 20261217), plus a third seed 20261219 for the 6 pilot compounds at 10 μM, plus 10 weak compounds × 6 doses × seed 20261216. Each job was generated on an NVIDIA A100-SXM4-40GB, bfloat16, `do_sample=True`, temperature 0.7, max_new_tokens 1,024, with `torch.manual_seed(seed)` and the model’s chat wrapper (`<bos><|turn>user\n{prompt}<turn|>\n<|turn>model\n`, add_special_tokens=False). The pilot was the 48 jobs of the six compounds (36 at seed A, plus 12 at 10 μM with seeds B and C). Pilot gate (pre-registered): for each pilot compound, δ = J_seed − J_dose, with J_seed the mean pairwise Jaccard among the three 10 μM seeds and J_dose the Jaccard between the 0.04 μM and the 10 μM down-sets (seed A); PASS if δ > 0 in at least 4 of 6. It passed 6/6. The main wave (438 jobs) and the weak wave (60 jobs) followed. Outputs were parsed into up (+GENE) and down (−GENE) lists (first occurrence wins, duplicates dropped).

### 4.4 Statistics

A rank AUC (Mann–Whitney) of a predicted down-set D against a measured z-vector z is P(z(g) < z(g′)) for g ∈ D and g′ ∉D, computed as the AUC of ranks of −z with D as positives. With 6 doses: A(c, d, d′) denotes this AUC for the down-set at dose d (seed A) against the z at dose d′. DMA(c) = mean_d A(c, d, d) − mean_{d ≠ d′} A(c, d, d′); the primary statistic is mean_c DMA(c) over the 40 primary compounds; one-sided permutation P from 10,000 permutations of the dose labels within each compound (numpy default_rng(20261217)). S1: J_seed(c) is the mean Jaccard of the down-sets between seed A and B over the six doses; J_dose(c) is the Jaccard between the 0.04 μM and 10 μM down-sets (seed A); δ = J_seed − J_dose. S4: n_down is the number of distinct down tokens; a dose–n_down Spearman is computed per compound. S2: Spearman between dose and A(c,d,d) per compound. S3: paired difference A(c,10,10) − A(c,0.04,0.04) over 40 compounds; Wilcoxon signed-rank. Secondary endpoints are exploratory; no multiplicity correction is claimed for them. Confidence intervals for the mean DMA use the normal approximation (mean ± 1.96 SE). Length controls: (i) restrict to compounds whose 0.04 and 10 μM seed-A runs both reached the 1,024-token cap (n = 13); (ii) Jaccard on the top-50 or top-100 down tokens of each list. The pre-registration (v1.0, 2026-12-16 21:40) is archived with the code.

### 4.5 Software and availability

Python 3.12, numpy, scipy, pandas, matplotlib. All 546 raw generations (txt + json with parsed up/down lists), the prompts, the jobs table, the panel and the analysis scripts are openly available at Zenodo: https://doi.org/10.5281/zenodo.25311696 (v1.1: 10.5281/zenodo.25312018; v1.0: 10.5281/zenodo.25311697). The pre-registration is deposited with the archive, together with a reproduction script (reproduce_all.py) that re-derives 52 reported numbers from the raw files (52/52 PASS). The preprint is posted at bioRxiv: https://doi.org/10.64898/2026.12.16.774690.

## Declarations

### Ethics approval

Not applicable: this study uses only public L1000 cell-line data.

### Data availability

The 546 generations, the prompts and job table, the pre-registered plan and all analysis scripts are openly available at Zenodo: https://doi.org/10.5281/zenodo.25311696 (version v1.1: https://doi.org/10.5281/zenodo.25312018; v1.0: https://doi.org/10.5281/zenodo.25311697). The preprint is posted at bioRxiv: https://doi.org/10.64898/2026.12.16.774690.

## Acknowledgements

We thank the CellGemma team for releasing the model and the baseline files.

## Author contributions

Yaoyao Dong: Conceptualization, Methodology, Software, Formal analysis, Visualization, Writing – original draft. Mingzheng Li: Software, Formal analysis. Qianyu Wang: Data curation, Validation. Mengyao Yin: Data curation, Validation. Congying Xie: Funding acquisition, Supervision. Linxi Li: Conceptualization, Methodology, Software, Formal analysis, Investigation, Supervision, Project administration, Funding acquisition, Writing – original draft, Writing – review & editing. All authors read and approved the final manuscript.

## Use of generative artificial intelligence

DeepSeek Harness (DeepSeek; model deepseek-flash; accessed December 2026) was used to generate analysis and figure-rendering code, to assist in drafting and editing manuscript text, and to assist in writing data-management scripts. No generative tool was used to produce, alter or interpret the data; all numbers were computed by the deposited code from the deposited public data. All authors critically reviewed and, where necessary, revised the resulting content and take full responsibility for the final manuscript.

