## Supplementary Table S1 for "Dose moves the output, not the accuracy: a pre-registered in-domain test of a cell-perturbation foundation model"

### Supplementary Table S1 — Article A6 panel and generations

#### S1a. Panel (40 primary + 10 weak controls)

| **#** | **role** | **compound** | **PubChem CID** | **SMILES** | **n_de 0.04** | **0.12** | **0.37** | **1.11** | **3.33** | **10.0** |
| --- | --- | --- | --- | --- | --- | --- | --- | --- | --- | --- |
| 1 | primary | CHIR-99021 | 9956119 | CC1=CN=C(N1)C2=CN=C(N=C2C3=C(C=C(C=C3)Cl)Cl)NCCNC4=NC=C(C=C4)C#N | 113 | 47 | 64 | 61 | 41 | 275 |
| 2 | primary | I-BET-762 | 46943432 | CCNC(=O)C[C@H]1C2=NN=C(N2C3=C(C=C(C=C3)OC)C(=N1)C4=CC=C(C=C4)Cl)C | 9 | 41 | 42 | 52 | 97 | 169 |
| 3 | primary | withaferin-a | 265237 | CC1=C(C(=O)O[C@H](C1)[C@@H](C)[C@H]2CC[C@@H]3[C@@]2(CC[C@H]4[C@H]3C[C@@H]5[C@]6([C@@]4(C(=O)C=C[C@@H]6O)C)O5)C)CO | 172 | 94 | 29 | 52 | 778 | 984 |
| 4 | primary | buparlisib | 16654980 | C1COCCN1C2=NC(=NC(=C2)C3=CN=C(C=C3C(F)(F)F)N)N4CCOCC4 | 262 | 50 | 71 | 70 | 44 | 611 |
| 5 | primary | pelitinib | 6445562 | CCOC1=C(C=C2C(=C1)N=CC(=C2NC3=CC(=C(C=C3)F)Cl)C#N)NC(=O)/C=C/CN(C)C | 12 | 59 | 68 | 80 | 122 | 466 |
| 6 | primary | ZSTK-474 | 11647372 | C1COCCN1C2=NC(=NC(=N2)N3C4=CC=CC=C4N=C3C(F)F)N5CCOCC5 | 88 | 23 | 53 | 75 | 81 | 433 |
| 7 | primary | AS-601245 | 10109823 | C1=CC=C2C(=C1)N=C(S2)C(C#N)C3=NC(=NC=C3)NCCC4=CN=CC=C4 | 944 | 66 | 28 | 387 | 772 | 296 |
| 8 | primary | mocetinostat | 9865515 | C1=CC=C(C(=C1)N)NC(=O)C2=CC=C(C=C2)CNC3=NC=CC(=N3)C4=CN=CC=C4 | 38 | 36 | 66 | 98 | 367 | 1112 |
| 9 | primary | osimertinib | 71496458 | CN1C=C(C2=CC=CC=C21)C3=NC(=NC=C3)NC4=C(C=C(C(=C4)NC(=O)C=C)N(C)CCN(C)C)OC | 22 | 39 | 64 | 39 | 17 | 502 |
| 10 | primary | BIX-01294 | 25150857 | CN1CCCN(CC1)C2=NC3=CC(=C(C=C3C(=N2)NC4CCN(CC4)CC5=CC=CC=C5)OC)OC | 40 | 21 | 28 | 32 | 22 | 164 |
| 11 | primary | QL-XI-92 | 73265214 | CC1=C(C=C(C=C1)C(=O)NC2=CC(=CC(=C2)NC(=O)C=C)C(F)(F)F)NC(=O)C3=CC=NO3 | 28 | 19 | 52 | 50 | 60 | 961 |
| 12 | primary | radicicol | 6323491 | C[C@@H]1C[C@@H]2[C@H](O2)/C=C\C=C\C(=O)CC3=C(C(=CC(=C3Cl)O)O)C(=O)O1 | 47 | 68 | 156 | 182 | 532 | 821 |
| 13 | primary | AZD-4547 | 51039095 | C[C@@H]1CN(C[C@@H](N1)C)C2=CC=C(C=C2)C(=O)NC3=NNC(=C3)CCC4=CC(=CC(=C4)OC)OC | 39 | 41 | 44 | 90 | 35 | 151 |
| 14 | primary | sunitinib | 5329102 | CCN(CC)CCNC(=O)C1=C(NC(=C1C)/C=C\2/C3=C(C=CC(=C3)F)NC2=O)C | 47 | 21 | 123 | 20 | 35 | 232 |
| 15 | primary | NVP-BHG712 | 16747388 | CC1=C(C=C(C=C1)C(=O)NC2=CC=CC(=C2)C(F)(F)F)NC3=C4C=NN(C4=NC(=N3)C5=CN=CC=C5)C | 19 | 24 | 29 | 30 | 36 | 159 |
| 16 | primary | afatinib | 10184653 | CN(C)C/C=C/C(=O)NC1=C(C=C2C(=C1)C(=NC=N2)NC3=CC(=C(C=C3)F)Cl)O[C@H]4CCOC4 | 34 | 38 | 51 | 69 | 16 | 404 |
| 17 | primary | BMS-387032 | 3025986 | CC(C)(C)C1=CN=C(O1)CSC2=CN=C(S2)NC(=O)C3CCNCC3 | 47 | 207 | 4974 | 6048 | 44 | 6413 |
| 18 | primary | CP-466722 | 44551660 | COC1=C(C=C2C(=C1)C(=NC=N2)N3C(=NC(=N3)C4=CC=CC=N4)N)OC | 206 | 140 | 129 | 118 | 74 | 182 |
| 19 | primary | LDN-193189 | 25195294 | C1CN(CCN1)C2=CC=C(C=C2)C3=CN4C(=C(C=N4)C5=CC=NC6=CC=CC=C56)N=C3 | 250 | 60 | 45 | 67 | 46 | 5457 |
| 20 | primary | SB-939 | 49855250 | CCCCC1=NC2=C(N1CCN(CC)CC)C=CC(=C2)/C=C/C(=O)NO | 37 | 77 | 265 | 796 | 1403 | 2606 |
| 21 | primary | CYT387 | 25062766 | C1COCCN1C2=CC=C(C=C2)NC3=NC=CC(=N3)C4=CC=C(C=C4)C(=O)NCC#N | 48 | 54 | 34 | 37 | 158 | 3360 |
| 22 | primary | celastrol | 122724 | CC1=C(C(=O)C=C2C1=CC=C3[C@]2(CC[C@@]4([C@@]3(CC[C@@]5([C@H]4C[C@](CC5)(C)C(=O)O)C)C)C)C)O | 40 | 115 | 38 | 47 | 1645 | 6080 |
| 23 | primary | tivozanib | 9911830 | CC1=CC(=NO1)NC(=O)NC2=C(C=C(C=C2)OC3=C4C=C(C(=CC4=NC=C3)OC)OC)Cl | 25 | 21 | 80 | 38 | 32 | 200 |
| 24 | primary | GSK-461364 | 15983966 | C[C@H](C1=CC=CC=C1C(F)(F)F)OC2=C(SC(=C2)N3C=NC4=C3C=C(C=C4)CN5CCN(CC5)C)C(=O)N | 131 | 75 | 71 | 69 | 127 | 195 |
| 25 | primary | dacomitinib | 11511120 | COC1=C(C=C2C(=C1)N=CN=C2NC3=CC(=C(C=C3)F)Cl)NC(=O)/C=C/CN4CCCCC4 | 26 | 29 | 44 | 57 | 28 | 267 |
| 26 | primary | saracatinib | 10302451 | CN1CCN(CC1)CCOC2=CC3=C(C(=C2)OC4CCOCC4)C(=NC=N3)NC5=C(C=CC6=C5OCO6)Cl | 57 | 39 | 38 | 40 | 50 | 2038 |
| 27 | primary | canertinib | 156414 | C=CC(=O)NC1=C(C=C2C(=C1)C(=NC=N2)NC3=CC(=C(C=C3)F)Cl)OCCCN4CCOCC4 | 116 | 138 | 130 | 85 | 113 | 137 |
| 28 | primary | GSK-1070916 | 46885626 | CCN1C=C(C(=N1)C2=CC=C(C=C2)NC(=O)N(C)C)C3=C4C=C(NC4=NC=C3)C5=CC=CC(=C5)CN(C)C | 38 | 47 | 32 | 77 | 63 | 378 |
| 29 | primary | KU-60019 | 15953870 | C[C@@H]1CN(C[C@@H](O1)C)CC(=O)NC2=CC3=C(C=C2)SC4=C(C3)C=CC=C4C5=CC(=O)C=C(O5)N6CCOCC6 | 66 | 20 | 343 | 106 | 56 | 325 |
| 30 | primary | AS-605240 | 10377751 | C1=CC2=NC=CN=C2C=C1/C=C/3\C(=O)NC(=O)S3 | 37 | 38 | 49 | 80 | 605 | 539 |
| 31 | primary | GSK-2126458 | 25167777 | COC1=C(C=C(C=N1)C2=CC3=C(C=CN=C3C=C2)C4=CN=NC=C4)NS(=O)(=O)C5=C(C=C(C=C5)F)F | 429 | 875 | 935 | 1086 | 1168 | 1964 |
| 32 | primary | geldanamycin | 5288382 | C[C@H]1C[C@@H]([C@@H]([C@H](/C=C(/[C@@H]([C@H](/C=C\C=C(\C(=O)NC2=CC(=O)C(=C(C1)C2=O)OC)/C)OC)OC(=O)N)\C)C)O)OC | 153 | 80 | 129 | 412 | 458 | 342 |
| 33 | primary | SU-11274 | 9549297 | CC1=C(NC(=C1C(=O)N2CCN(CC2)C)C)/C=C\3/C4=C(C=CC(=C4)S(=O)(=O)N(C)C5=CC(=CC=C5)Cl)NC3=O | 46 | 49 | 134 | 226 | 70 | 147 |
| 34 | primary | entinostat | 4261 | C1=CC=C(C(=C1)N)NC(=O)C2=CC=C(C=C2)CNC(=O)OCC3=CN=CC=C3 | 43 | 20 | 55 | 106 | 161 | 840 |
| 35 | primary | BMS-509744 | 11467730 | CC1=CC(=C(C=C1SC2=CN=C(S2)NC(=O)C3=CC=C(C=C3)CNC(C)C(C)(C)C)C(=O)N4CCN(CC4)C(=O)C)OC | 45 | 140 | 54 | 33 | 365 | 216 |
| 36 | primary | PF-562271 | 11713159 | CN(C1=C(C=CC=N1)CNC2=NC(=NC=C2C(F)(F)F)NC3=CC4=C(C=C3)NC(=O)C4)S(=O)(=O)C | 56 | 67 | 55 | 48 | 72 | 6102 |
| 37 | primary | nilotinib | 644241 | CC1=C(C=C(C=C1)C(=O)NC2=CC(=CC(=C2)C(F)(F)F)N3C=C(N=C3)C)NC4=NC=CC(=N4)C5=CN=CC=C5 | 29 | 26 | 23 | 48 | 38 | 590 |
| 38 | primary | PD-184352 | 6918454 | C1CC1CONC(=O)C2=C(C(=C(C=C2)F)F)NC3=C(C=C(C=C3)I)Cl | 80 | 66 | 58 | 115 | 115 | 564 |
| 39 | primary | PHA-767491 | 11715767 | C1CNC(=O)C2=C1NC(=C2)C3=CC=NC=C3 | 67 | 22 | 14 | 30 | 79 | 158 |
| 40 | primary | BI-2536 | 11364421 | CC[C@@H]1C(=O)N(C2=CN=C(N=C2N1C3CCCC3)NC4=C(C=C(C=C4)C(=O)NC5CCN(CC5)C)OC)C | 188 | 100 | 191 | 182 | 264 | 1052 |
| 1 | weak | AGK-2 | 2130404 | C1=CC2=C(C=CC=N2)C(=C1)NC(=O)/C(=C/C3=CC=C(O3)C4=C(C=CC(=C4)Cl)Cl)/C#N | 19 | 29 | 287 | 59 | 29 | 13 |
| 2 | weak | BIX-02189 | 135659062 | CN(C)CC1=CC(=CC=C1)N=C(C2=CC=CC=C2)C3=C(NC4=C3C=CC(=C4)C(=O)N(C)C)O | 122 | 112 | 52 | 29 | 36 | 36 |
| 3 | weak | CTB | 729859 | CCOC1=CC=CC=C1C(=O)NC2=CC(=C(C=C2)Cl)C(F)(F)F | 25 | 34 | 26 | 24 | 22 | 16 |
| 4 | weak | GDC-0879 | 11717001 | C1C/C(=N\O)/C2=C1C=C(C=C2)C3=CN(N=C3C4=CC=NC=C4)CCO | 24 | 34 | 37 | 27 | 42 | 24 |
| 5 | weak | HG-6-64-01 | 67348071 | CCN1CCN(CC1)CC2=C(C=C(C=C2)NC(=O)C3=CC(=C(C=C3)C)C=CC4=CN=C5C(=C4OC)C=CN5)C(F)(F)F | 38 | 69 | 938 | 81 | 180 | 40 |
| 6 | weak | IOX2 | 54685215 | C1=CC=C(C=C1)CN2C3=CC=CC=C3C(=C(C2=O)C(=O)NCC(=O)O)O | 30 | 36 | 51 | 18 | 29 | 37 |
| 7 | weak | TAK-715 | 9952773 | CCC1=NC(=C(S1)C2=CC(=NC=C2)NC(=O)C3=CC=CC=C3)C4=CC=CC(=C4)C | 30 | 58 | 36 | 118 | 36 | 33 |
| 8 | weak | epigallocatechin-gallate-(-) | 65064 | C1[C@H]([C@H](OC2=CC(=CC(=C21)O)O)C3=CC(=C(C(=C3)O)O)O)OC(=O)C4=CC(=C(C(=C4)O)O)O | 34 | 18 | 24 | 20 | 17 | 19 |
| 9 | weak | idelalisib | 11625818 | CC[C@@H](C1=NC2=C(C(=CC=C2)F)C(=O)N1C3=CC=CC=C3)NC4=NC=NC5=C4NC=N5 | 40 | 11 | 16 | 76 | 51 | 31 |
| 10 | weak | rucaparib | 9931954 | CNCC1=CC=C(C=C1)C2=C3CCNC(=O)C4=C3C(=CC(=C4)F)N2 | 28 | 18 | 22 | 25 | 23 | 21 |

#### S1b. Generation design

| **wave** | **jobs** | **seeds** | **definition** |
| --- | --- | --- | --- |
| pilot | 48 | A, B, C | 6 compounds x 6 doses x seed A (36) + 10 uM x seeds B, C (12) |
| main | 438 | A, B | remaining primary runs |
| weak | 60 | A | 10 weak-control compounds x 6 doses |
| **total** | **546** |  |  |

Seed A = 20261216; B = 20261217; C = 20261219. Decoder: tahoe. max_new_tokens 1,024; temperature 0.7; A100 bf16-offload.

Raw generations: data/runs/ (546 json + 546 txt).

ull_out_202612176_out\ (546 json + 546 txt).
